# Inferring effective interactions from multicomponent phase coexistence

**DOI:** 10.64898/2026.12.10.772934

**Authors:** Advait Athreya, Shuming Liu, Bin Zhang

## Abstract

Connecting the molecular composition of biomolecular condensates to the interactions among their components is a central challenge in understanding phase separation. Inferring effective interactions directly from measured phase-coexistence compositions offers a promising route to establishing this connection. Here we develop an analytical framework based on Flory–Huggins solution theory and a rank-one approximation of the interaction matrix. This approximation yields an explicit relationship between coexistence compositions and effective pairwise contact energies. Molecular dynamics simulations support the approach by reproducing relative phase compositions and partitioning tendencies across mixtures containing up to 100 component types. Applying the framework to experimental condense-seq data yields nucleosome interaction energies that closely track histone-modification patterns, with associations that depend on cell type and condensing agent. These results support the physical interpretation of the inferred energies as effective interactions reflecting the biochemical properties of native nucleosomes under the measurement conditions. As high-throughput measurements of multicomponent phase coexistence become increasingly available, this framework could provide a practical route to interpreting condensate composition and constructing experimentally informed models of complex biomolecular mixtures.

## Introduction

Biomolecular condensates organize the intracellular environment through the selective association of proteins, nucleic acids, and other macromolecules.^1–6^ Their composition emerges from collective molecular interactions that favor the enrichment of some components over others. Understanding these interactions is central to explaining how condensates assemble and respond to changes in molecular sequence, chemical modification, or solution conditions. A major goal is therefore to connect microscopic interactions with the collective phase behavior of complex molecular mixtures.^7–21^

Computational modeling offers a natural framework for establishing this connection. Atomistic molecular dynamics simulations can, in principle, resolve intermolecular interactions directly,^22–35^ but their computational cost limits access to the spatial and temporal scales associated with phase separation. Coarse-grained models have consequently become an indispensable tool for studying biomolecular condensates. ^36–46^ Considerable progress has been made in developing transferable force fields that aim to predict phase behavior across molecular sequences and solution conditions. ^47–59^

Many of these models describe interactions between constituent chemical units, such as amino-acid residues in proteins. A complementary strategy is to assign effective interactions to individual molecular components,^60^ such as whole proteins or nucleosomes. Inferring these interactions directly from measured phase-coexistence compositions would provide parameters constrained by the collective behavior of the specific mixture under the experimental conditions.

Recent advances in high-throughput experiments make this strategy increasingly accessible by resolving how individual components partition between dilute and condensed phases.^61,62^ Condense-seq, for example, measures the partitioning of native nucleosomes extracted from cells following induced condensation, linking nucleosome condensability to genomic position.^61^ These measurements allow the molecular diversity of chromatin to be related to its phase behavior. Complementary assays measure the partitioning of protein-derived sequences at the proteome scale, extending this approach to other complex molecular mixtures.^62^ Together, these experiments raise a shared theoretical question: what can the compositions of coexisting phases tell us about the interactions among their components?

Translating coexistence measurements into interaction energies presents an inverse statistical mechanical problem. At equilibrium, the chemical potential of every component must match between the coexisting phases.^63^ Within a specified thermodynamic model, evaluating these conditions at the measured compositions constrains the underlying interactions. For a mixture containing *N* solute species, however, a single pair of coexisting phases supplies only *O*(*N* ) constraints, whereas a general pairwise interaction model contains *O*(*N*^2^) parameters. Recovering the full interaction matrix from coexistence compositions alone is therefore underdetermined and requires additional measurements or assumptions about the structure of the interactions.

Here we develop an analytical framework for inferring effective pairwise contact energies from multicomponent phase coexistence. Starting from Flory–Huggins solution theory, ^64,65^ we introduce a rank-one representation of the interaction matrix that reduces the number of unknown parameters from *O*(*N*^2^) to *O*(*N* ). This approximation makes the inverse problem analytically tractable, yielding an explicit relationship between coexistence compositions and effective interaction energies. We assess the inferred interactions using molecular simulations of synthetic multicomponent mixtures, comparing prescribed and simulated phase compositions and partitioning behavior across different conditions.

We then apply the framework to condense-seq measurements to infer a genome-wide landscape of effective internucleosome interactions. Comparisons with histone-mark ChIP-seq signals from matched cell types reveal associations that depend on the histone mark, cell type, and condensing agent. These results connect the inferred interaction landscape to chromatin state under the experimental conditions. Although illustrated using nucleosomes, the framework provides a route from multicomponent coexistence measurements to effective interaction parameters for other molecular mixtures in which a rank-one description is appropriate.

## Results

### Inferring interaction energies from phase coexistence

We consider a solution containing *N* solute species and a solvent that separates into dilute (*α* = 0) and condensed (*α* = 1) phases. The measured compositions are the solute volume fractions 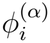, with total solute volume fraction 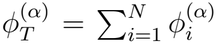 and solvent volume fraction 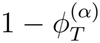 . Our objective is to infer effective pairwise contact energies *ϵ*_*ij*_ from these compositions.

We use a Flory–Huggins lattice description in which each solvent molecule occupies one site and every solute molecule occupies *v* sites. We assign each solute species a dimensionless interaction propensity *x*_*i*_ and parameterize the contact energies as

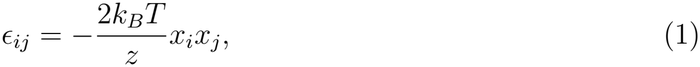

where *z* is the lattice coordination number. This rank-one representation determines cross-species contact energies from the individual interaction propensities rather than treating each contact energy as an independent parameter.

Taking the solvent as an inert reference, the free energy per lattice site, in units of *k*_*B*_*T*, is

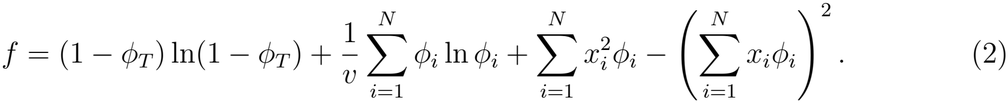

The first two terms describe mixing entropy, while the final two terms together describe the energetic contribution under the assumed mixing rule.

At equilibrium, the chemical potentials of every component, including the solvent, must match between phases. Under the rank-one interaction model, subtracting the solvent chemical-potential matching condition from the normalized solute condition gives the exchange chemical-potential constraints

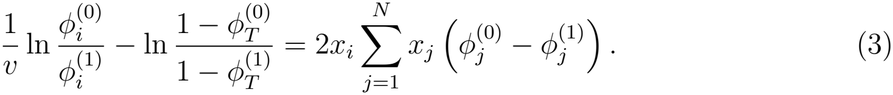

These exchange equations have an explicit inverse solution. Define

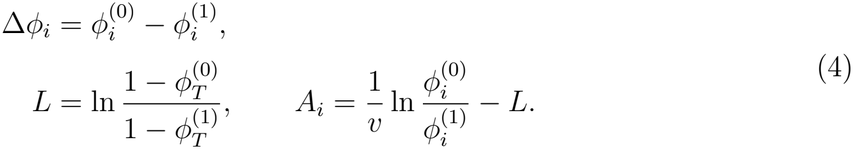

Then, for a nonzero shared scalar *S* = Σ_*j*_ *x*_*j*_Δ*ϕ*_*j*_,

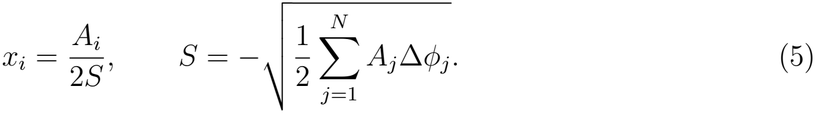

We choose the negative square-root branch as a sign convention.

Equation 5 reveals a simple relation between partitioning and interactions: within a given mixture, the inferred interaction propensities vary linearly with the logarithmic partition ratio. Components enriched in the condensed phase have positive propensities under the chosen sign convention, with greater enrichment corresponding to larger *x*_*i*_ and stronger self-attraction.

Together, these expressions provide an analytical route from coexistence compositions to effective contact energies under the stated interaction model. Details of the free-energy and chemical-potential derivation are provided in the Supporting Information.

### Molecular simulations assess interactions inferred from synthetic compositions

To test whether interactions inferred from the lattice theory capture partitioning in a continuous space model, we generated synthetic coexistence compositions and used them to parameterize molecular dynamics simulations. For each mixture, we selected the number of particle types *N* and the dilute-phase total solute volume fraction 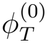, then generated relative abundances for the components in each phase. We determined the condensed-phase total 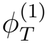 by enforcing solvent chemical-potential matching, which is equivalent to osmotic-pressure balance in this model (Supporting Information). We inferred the interaction propensities from these compositions using Equation 5.

We converted the inferred propensities to pairwise contact energies using Equation 1 and used −*ϵ*_*ij*_ as the well depth of the Lennard–Jones potentials that describe the interactions among various components in the simulations. The simulated systems contained 10,000 particles with equal populations of *N* = 10, 50, or 100 types. We set *v* = 1 for the lattice inference; the continuous space simulations contained no explicit solvent. Simulation and analysis details are provided in the Methods. We assessed agreement with the prescribed compositions by comparing both the absolute component volume fractions in each phase and the condensed-to-dilute partition ratios, expressed as condensability scores (Equation 8). ^61^

For the representative *N* = 10 system, the inferred interactions produced a condensed slab surrounded by a dilute phase (Figure 1A and B). The simulated component volume fractions followed similar species-dependent patterns to the prescribed values, although their absolute magnitudes differed (Figure 1C). The corresponding condensability scores were strongly correlated with the prescribed scores (Figure 1D; Pearson *r* = 0.98). Both comparisons showed strong correlations in larger mixtures: for *N* = 50 and *N* = 100, correlations between simulated and prescribed component volume fractions ranged from *r* = 0.81 to 0.96, while condensability correlations were *r* = 0.90 and 0.97, respectively (Figure 2). These results indicate that the inferred interactions capture species-dependent variation in both phase composition and partitioning across mixtures of increasing complexity.

**Figure 1:**
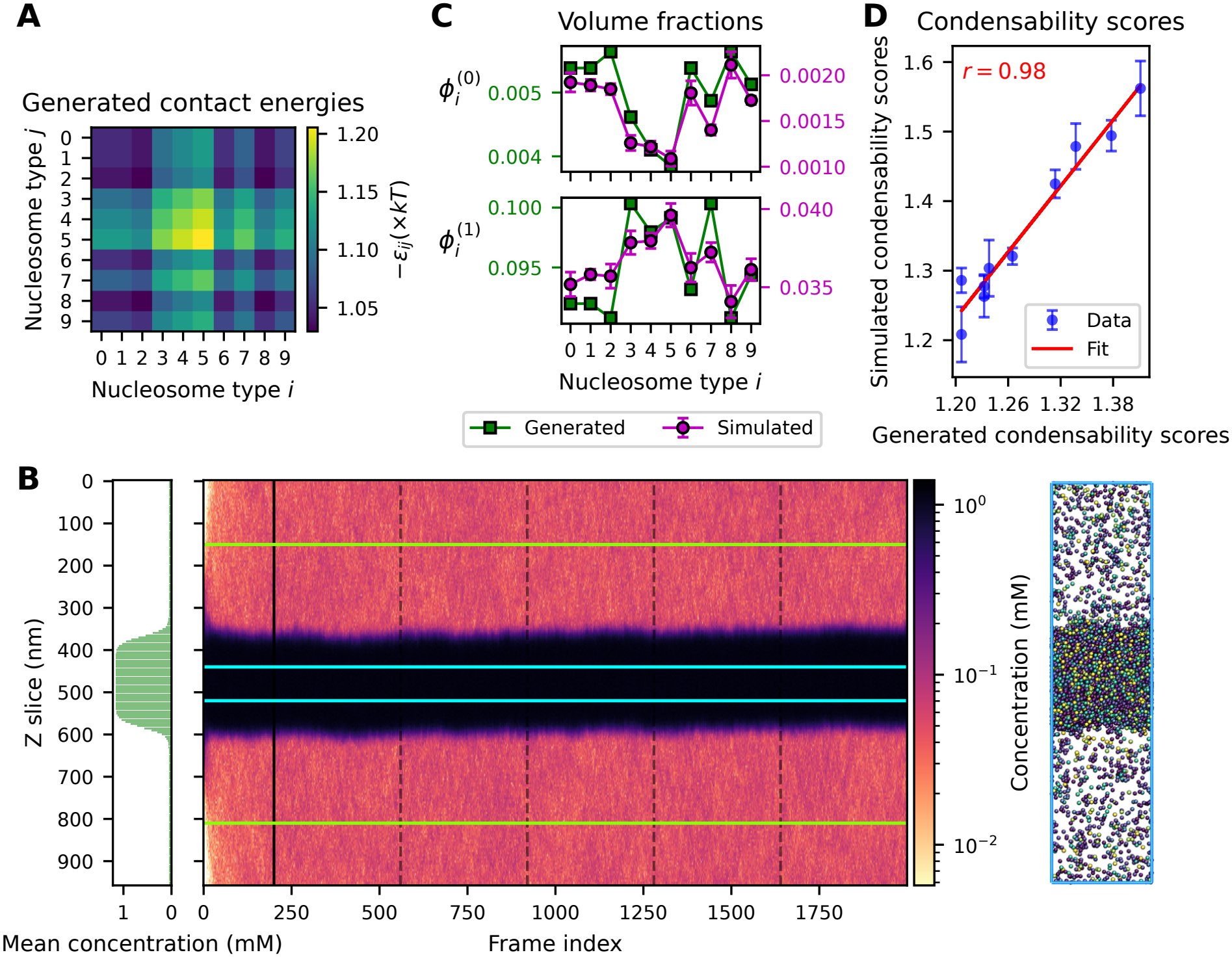
Molecular-dynamics assessment of inferred contact energies for a representative system (*N* = 10; prescribed phase totals 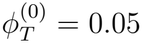 and 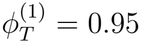). (A) Inferred pairwise contact energies, shown as −*ϵ*_*ij*_*/k*_*B*_*T* ; larger values indicate stronger attraction. (B) Concentration kymograph along the long axis of the slab, calculated in 5 nm slices after translating each frame to center the particle system. The mean concentration profile is shown at left and a representative snapshot at right. Cyan lines delimit the condensed-phase window (*±*40 nm from the center); lime-green lines delimit the dilute-phase windows extending 150 nm inward from each periodic edge. The solid vertical line marks the convergence cutoff (frame 200), and dashed lines divide the remaining trajectory into five blocks used for the statistics in (C) and (D). (C) Prescribed (green, left axes) and simulated (magenta, right axes) volume fractions for each type in the dilute (top) and condensed (bottom) phases. Simulated phase totals (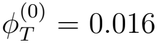 and 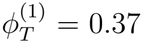) differ from the prescribed totals; values are means *±* s.d. across the five trajectory blocks. (D) Simulated versus prescribed condensability scores, 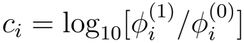, with one point per particle type. Error bars show the s.d. across blocks; the red line is a linear fit (slope 1.58; Pearson *r* = 0.98).

**Figure 2:**
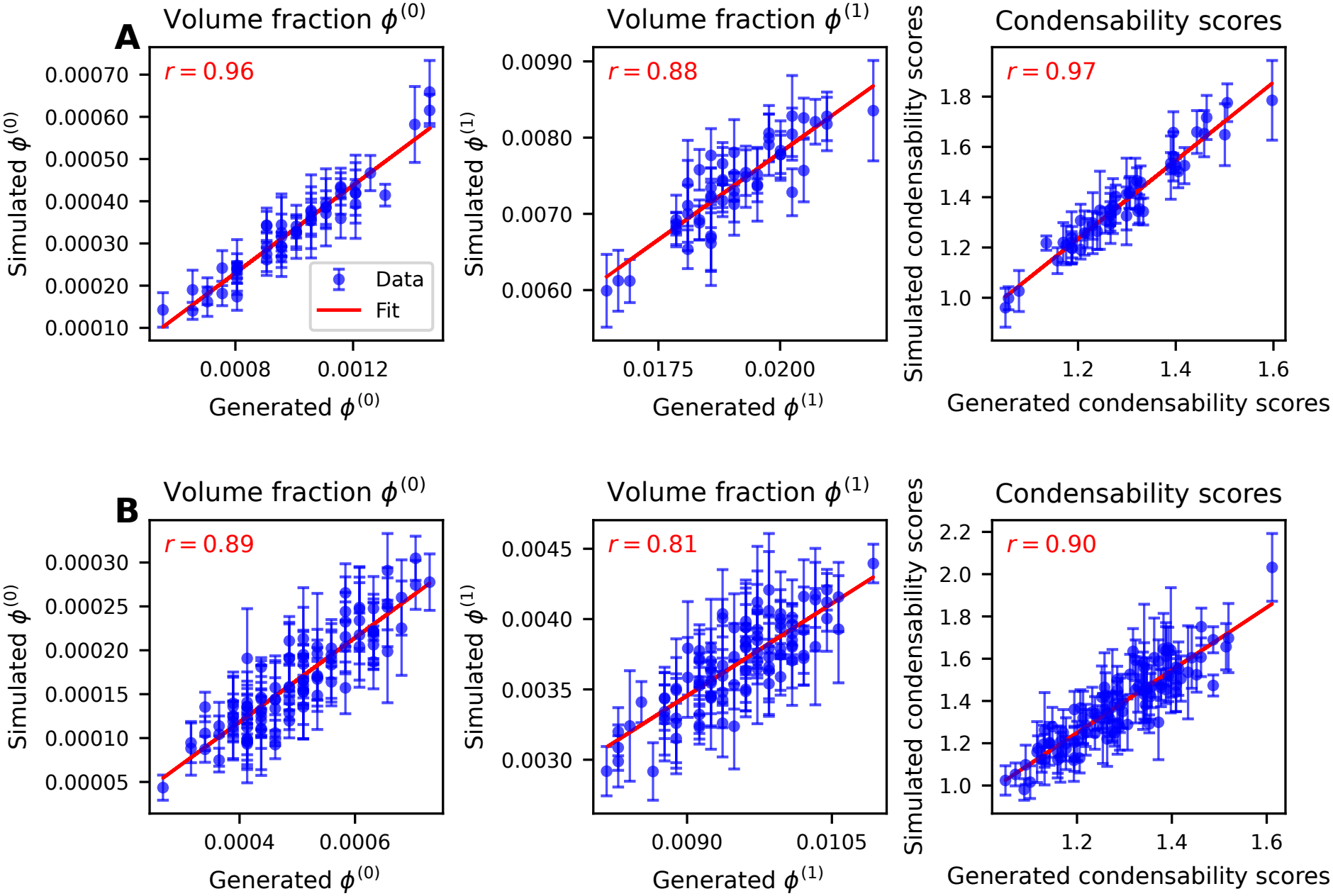
Prescribed and simulated phase compositions and partitioning for mixtures with more particle types. Each row shows, from left to right, simulated versus prescribed dilute-phase volume fraction 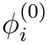, condensed-phase volume fraction 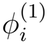, and condensability score for (A) *N* = 50 and (B) *N* = 100, with 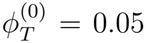, 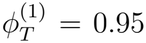. Points show per-type values; simulated values are means *±* s.d. across five trajectory blocks. Red lines are linear fits, with Pearson *r* values indicated. Condensability fit slopes are 1.55 (A) and 1.48 (B).

To examine how agreement depends on phase concentrations, we simulated additional *N* = 10 mixtures with a sweep over 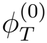 and compared their simulated and prescribed condensability scores (Figure S1). Agreement remained strong across most conditions. We observed weaker correlations in a subset of conditions, particularly when 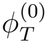 was very small. These outlying cases had fewer particles in the dilute-phase sampling windows (Figure S2), consistent with noisier species-resolved concentration estimates and condensability scores. Thus, limited sampling likely contributes to the reduced correlations at the extremes of the sweep.

The correlations capture relative partitioning more closely than absolute phase concentrations. For example, in the representative *N* = 10 system, the simulated phase totals were 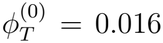 and 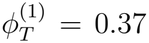, compared with prescribed totals of 0.05 and 0.95; the condensability fit slopes were 1.58, 1.55, and 1.48 for the representative *N* = 10, 50, and 100 systems, respectively. These quantitative differences may arise in part because the inferred interactions come from a lattice free-energy model, whereas the simulations use continuous space Lennard–Jones interactions.

### Condense-seq derived nucleosome interaction energies reflect chromatin state

The strong correlations between simulated and prescribed condensability scores support the validity of the inference framework and the interpretation of the derived contact energies as effective physical interactions governing component partitioning. We therefore applied the framework to condense-seq measurements of native nucleosomes^61^ to examine how the inferred interactions relate to the biochemical diversity of chromatin.

We analyzed spermine-induced condensation of nucleosomes from GM12878 lymphoblastoid cells and H1 human embryonic stem cells, together with HP1α-induced condensation of H1 nucleosomes. For each cell type, the spermine datasets included titration points 4 and 8 (TP4 and TP8), corresponding to lower and higher spermine concentrations in the original titration series. These samples allow comparisons across cell types and spermine concentrations, while the H1 HP1α sample allows us to examine the effect of changing the condensing agent.

Histone modifications and variants can alter nucleosome interactions^43,61,66–82^. We therefore compared the inferred self-contact energies *ϵ*_*ii*_, calibrated as described in the Methods, with histone-mark ChIP-seq signals from the matched cell types. ^83,84^ We computed Spearman correlations in 200 bp bins and after averaging to 10 kb bins to examine associations at local and broader genomic scales (Figure 3). More negative *ϵ*_*ii*_ indicates stronger attraction, so negative correlations associate a mark with stronger inferred self-attraction, whereas positive correlations associate it with weaker attraction.

**Figure 3:**
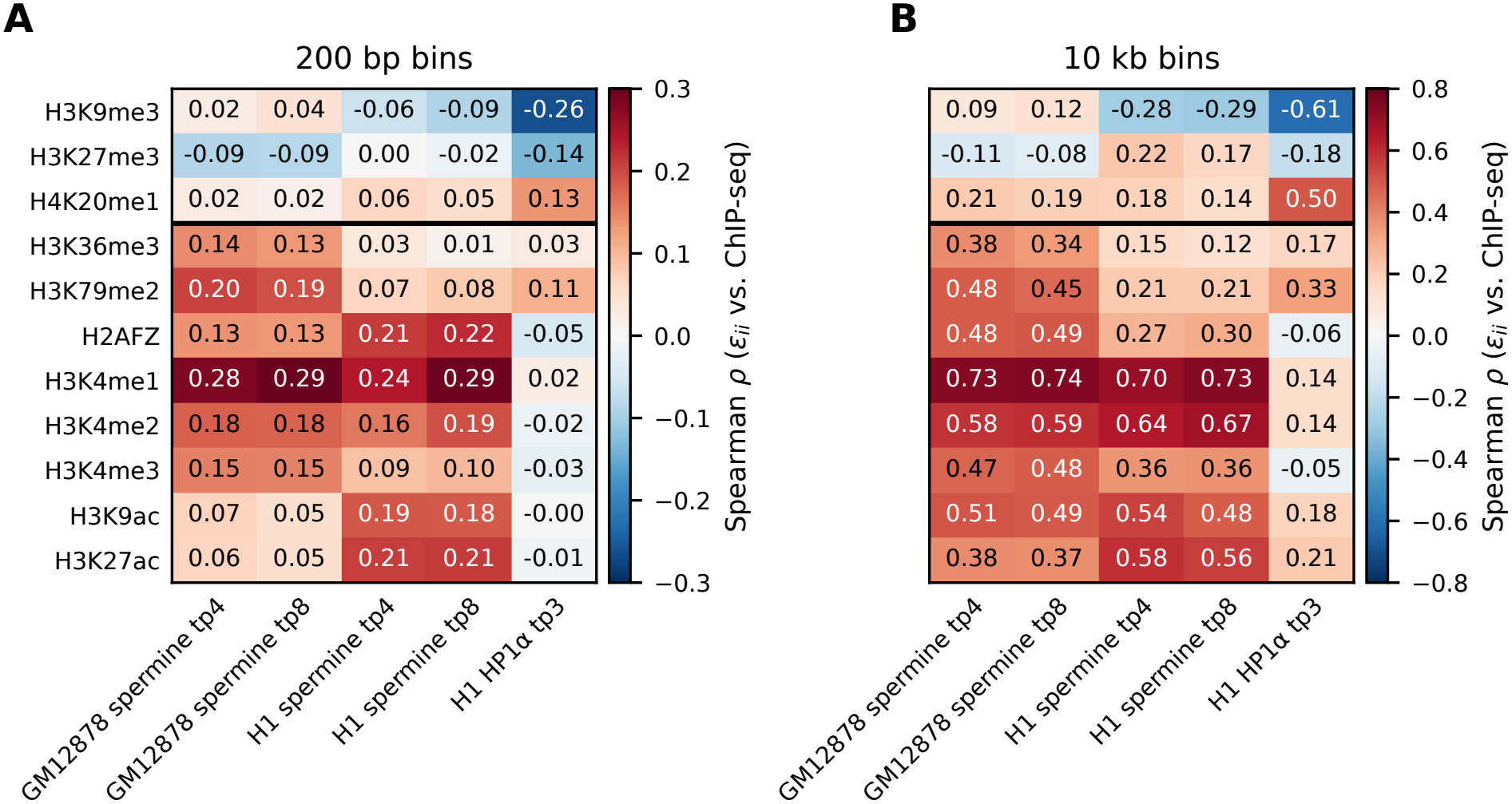
Spearman correlation between the self-contact energy *ϵ*_*ii*_ and histone-mark ChIP-seq signal for each condense-seq sample, computed in 200 bp bins (A, left) and after averaging both to 10 kb bins (B, right). Marks above the line are associated with repressed chromatin, marks below with active chromatin. Negative *ϵ*_*ii*_ is attractive, so a negative correlation means bins enriched in that mark attract more strongly. “tp” denotes the titration point of the condensing agent; spermine TP4 and TP8 correspond to the lower and higher spermine conditions, respectively.

Across the spermine conditions, the inferred energies showed consistent associations with several marks of active chromatin. H3K4me1 was positively correlated with *ϵ*_*ii*_ at both titration points in both cell types, reaching Spearman correlations of *ρ* = 0.70–0.74 at 10 kb resolution. H3K4me1-enriched regions therefore tended to have weaker inferred self-attraction. H3K4me2, H3K9ac, and H3K27ac also showed positive correlations.

The H3K9me3 association depended on both cell type and condensing agent. At 10 kb resolution, correlations with *ϵ*_*ii*_ were weakly positive in GM12878 under spermine, negative in H1 under spermine (*ρ* = −0.28 and −0.29), and more strongly negative in H1 under HP1α (*ρ* = −0.61). Thus, H3K9me3-enriched regions were associated with stronger inferred attraction in H1, particularly under HP1α-induced condensation, while the GM12878 spermine samples showed a weak association in the opposite direction.

Representative genomic tracks show the inferred energy profiles alongside H3K4me1, H3K27ac, and H3K9me3 signals in selected regions from GM12878 and H1 (Figure 4).

**Figure 4:**
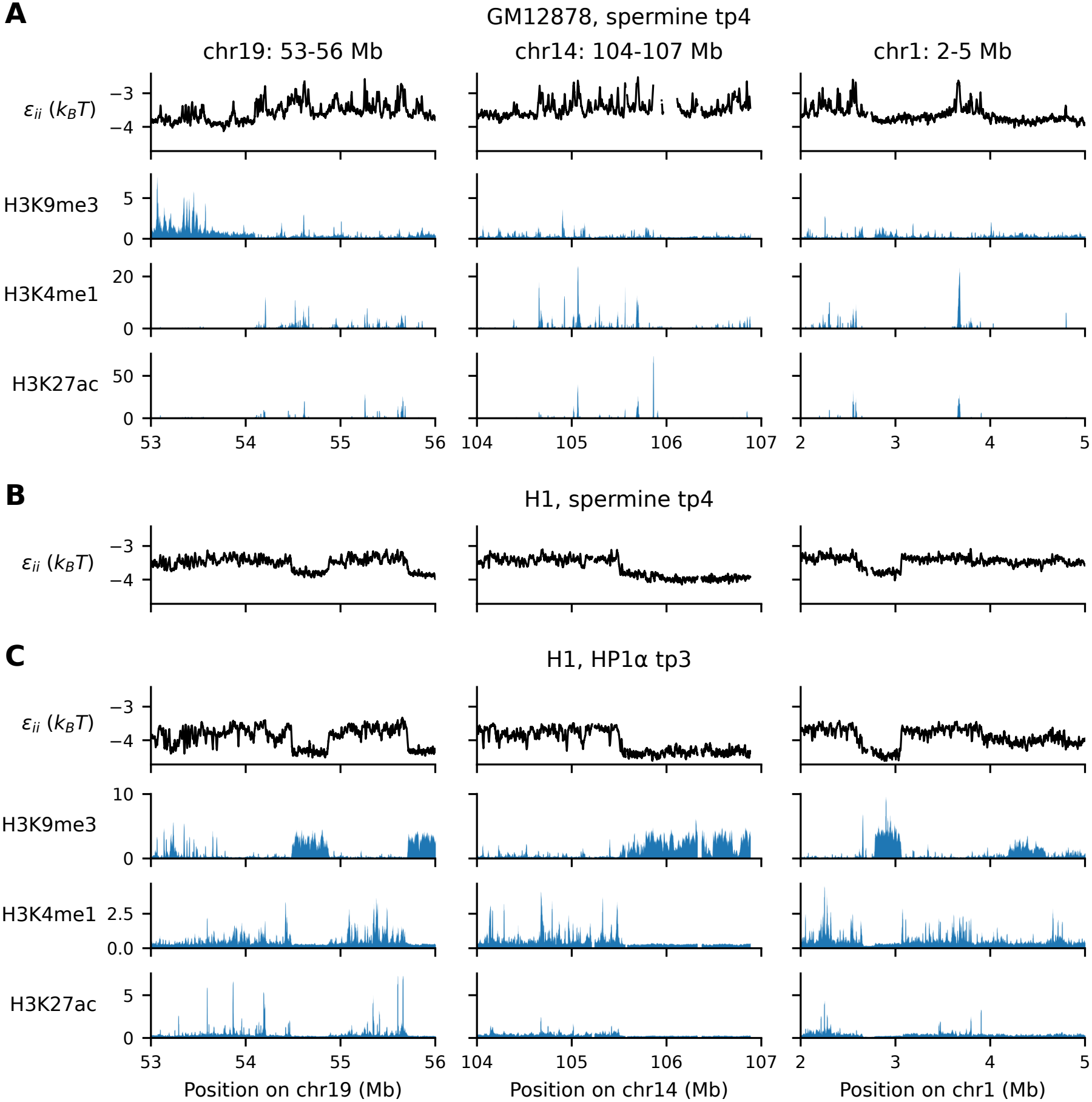
Self-contact energy *ϵ*_*ii*_ (top row of each panel) and histone-mark ChIP-seq signal from the matching cell type (rows below) along three genomic regions (hg38), for GM12878 with spermine (A, top), H1 with spermine (B, middle), and H1 with HP1*α* (C, bottom). All tracks are 200 bp bins smoothed with a 10 kb running mean. More negative *ϵ*_*ii*_ is more attractive. The regions were selected from those in which *ϵ*_*ii*_ follows H3K9me3 and H3K4me1 most closely in the two H1 samples; (B) and (C) share the same H1 ChIP-seq tracks.

The H3K4me1 association may partly reflect accompanying histone acetylation. H3K4me1 marks enhancer chromatin, and active enhancers can additionally carry H3K27ac. Acetylation neutralizes positive lysine charges and can weaken nucleosome interactions;^76,79,85–88^ controlled measurements have also shown reduced spermine-induced condensability of acetylated nucleosomes.^61^ However, H3K27ac itself showed weaker correlations with the inferred energies than H3K4me1. The two marks identify overlapping but distinct chromatin populations, whose nucleosomes may differ in other histone modifications, histone variants, and potentially DNA sequence features. These accompanying properties could contribute to the different correlations.

Differences in chromatin context may also contribute to the contrasting H3K9me3 associations under spermine. Previous work reported H3K9me3 enrichment in some active regions in GM12878 and a lower abundance of H3K9me3-enriched loci in H1. ^89^ Consequently, H3K9me3-associated regions may contain different combinations of accompanying modifications and histone variants in the two cell types.

The stronger negative association with H3K9me3 under HP1α is consistent with the selective binding of HP1α to this modification.^90,91^ Preferential binding can promote nucleosome association and yield more attractive effective interactions in H3K9me3-rich regions. Together, these results suggest that the inferred energies reflect the combined physicochemical properties of native nucleosomes and their interactions with the condensing agent.

## Discussion

We developed an analytical framework connecting multicomponent phase coexistence to effective pairwise contact energies. A rank-one representation of the interaction matrix makes the inverse problem tractable and reveals an explicit relationship between interaction propensities and logarithmic partition ratios. Molecular simulations support the physical interpretation of the inferred parameters through strong correlations between prescribed and simulated partitioning tendencies. Applying the framework to native nucleosomes further connects the inferred interaction landscape to chromatin features and the experimental conditions used to induce condensation.

The inferred nucleosome contact energies provide a route to parameterizing polymer simulations of genome organization. Park et al. demonstrated that condensability-informed polymer simulations can reproduce genomic compartmentalization. ^61^ The present framework supplies a thermodynamic interpretation of partitioning measurements in terms of effective contact energies. Extending this approach to nucleosome-resolution simulations would allow more detailed examination of how variation in nucleosome interactions contributes to local chromatin organization.^92^ In particular, it would be interesting to test whether these interactions can reproduce the compact domains, nucleosome clutches, and surface exposure of active regulatory regions identified by Paggi et al. ^93^ using contact-map-informed simulations. Such comparisons could assess whether independently measured partitioning contains sufficient information to explain structural features across genomic scales.

The framework also suggests applications beyond chromatin. Proteome-scale partitioning assays now characterize interactions across large libraries of protein sequences. For example, condensate partitioning by mRNA display measures the partitioning of peptides derived from intrinsically disordered regions into a defined scaffold condensate.^62^ Adapting our framework to these experiments could connect sequence-dependent partitioning to effective interactions with the scaffold and help inform coarse-grained protein models.

Several assumptions delimit the interpretation of the inferred energies. The rank-one representation assigns a single interaction propensity to each component and cannot capture arbitrary patterns of pairwise specificity. The lattice description, equal solute volumes, and solvent reference also simplify the molecular environments represented in the experiments. Moreover, the inferred energies are effective parameters under the measurement conditions: interactions mediated by spermine, HP1α, or other condensing agents are incorporated into them. Their transfer to other solution conditions or simulation representations therefore requires assessment.

## Methods

### Synthetic phase compositions and interaction inference

We generated synthetic mixtures with *N* = 10, 50, or 100 particle types by randomly sampling normalized relative compositions 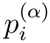 in each phase, with 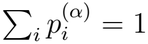. For a specified dilute-phase total 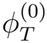, we set 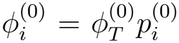 and determined the condensed-phase total by solving the solvent-equilibrium condition *R* = 0, with 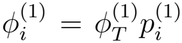 and 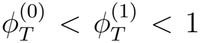.

The compatibility condition is derived in the Supporting Information.

We set the lattice volume factor to *v* = 1 and the coordination number to *z* = 6. Interaction propensities were inferred from the resulting phase compositions according to Equation 5, and pairwise contact energies were calculated using Equation 1.

### Molecular dynamics simulations

Each system contained 10 000 unbonded particles with equal populations of the *N* types, a common mass of 2.32 *×* 10^5^ Da, and Lennard–Jones size parameter *σ* = 10 nm. Simulations were performed in OpenMM^94^ using

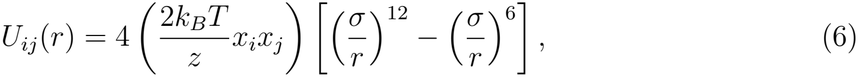

with cutoff *r*_*c*_ = 3*σ*, periodic boundary conditions, and no explicit solvent.

Particles were initially placed in a cubic box at a nominal concentration of 1.2 mM. After energy minimization, systems were relaxed for 0.5 *μ*s using Langevin dynamics at 300 K, with friction coefficient 5 *×* 10^−5^ ps^−1^ and timestep 10 ps. The box length along *z* was then increased fourfold without rescaling the particle coordinates to create a slab geometry. Following a second energy minimization, production simulations were run for 10 *μ*s, with configurations saved every 5 ns.

### Trajectory analysis and simulation statistics

Trajectories were analyzed using MDAnalysis. Each frame was translated using the system center of mass and wrapped into the periodic box. Concentration profiles along *z* were calculated in 5 nm slices. Phase compositions were measured in the central 80 nm for the condensed phase and within 150 nm of each periodic edge for the dilute phase.

After discarding the first 200 frames, each trajectory was divided into five contiguous blocks. Component volume fractions were estimated from particle counts and the sampling-window volumes:

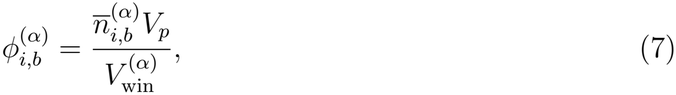

where 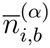 is the mean number of particles of type *i* in phase window *α* during block *b*, and *V*_*p*_ = *πσ*^3^*/*6. Reported values are means and standard deviations across the five blocks.

Partitioning was quantified using the condensability score ^61^

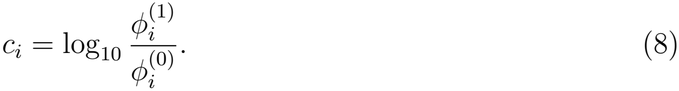

Scores were calculated separately for each block; species with either phase volume fraction at or below 10^−12^ in any block were excluded from condensability comparisons.

### Condense-seq datasets and sequencing analysis

Native-nucleosome condense-seq data were obtained from Park et al. ^61^ We analyzed five conditions: spermine-induced condensation in GM12878 and H1 cells at titration points 4 and 8, and HP1α-induced condensation in H1 cells at titration point 3.

Paired-end reads were aligned to hg38/GRCh38 using Bowtie2 and processed with SAMtools and BEDTools to obtain fragment-coverage tracks. Properly paired alignments with an alignment edit distance no greater than ten were retained. Coverage was summarized in fixed 200 bp genomic bins, excluding bins overlapping the hg38 ENCODE blacklist, version 2.

### Estimating genomic phase compositions

Let 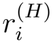 and 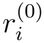 denote input and supernatant coverage in bin *i*, and let *C*_*H*_ and *C*_0_ be their respective totals over nonblacklisted bins. Using the experimentally measured soluble fraction *s*, input DNA concentration *D*_*H*_ = 50 ng *μ*l^−1^, and nucleosome-volume conversion factor *η* = 2.5 *×* 10^−6^ *μ*l ng^−1^ of DNA, we estimated the dilute-phase total as 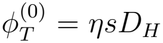 .

Before filtering bins, the coverage-derived relative fractions were

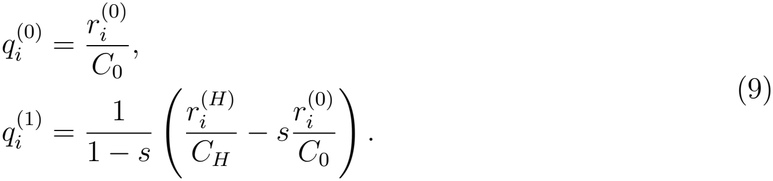

We restricted the analysis to chromosomes 1–22, X, and Y, and excluded bins for which either phase had a nonfinite or nonpositive coverage-derived fraction. Equivalently, retained bins had positive finite species volume fractions in both phases, so that their logarithmic partition ratios were defined. For the retained bin set *V*, we renormalized the relative fractions separately in each phase,

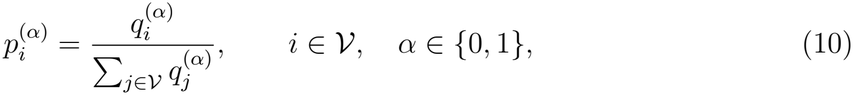

so that each retained phase composition summed to one. The condensed-phase total 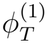 was then solved from the solvent-compatibility condition *R* = 0 using these normalized compositions. The species volume fractions used in the inversion were 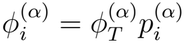.

### Inferred interaction energies for native nucleosomes

For each retained bin, we used the exact inverse solution with lattice volume factor *v* = 1. We first solved *R* = 0 for 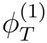 as described above, then defined

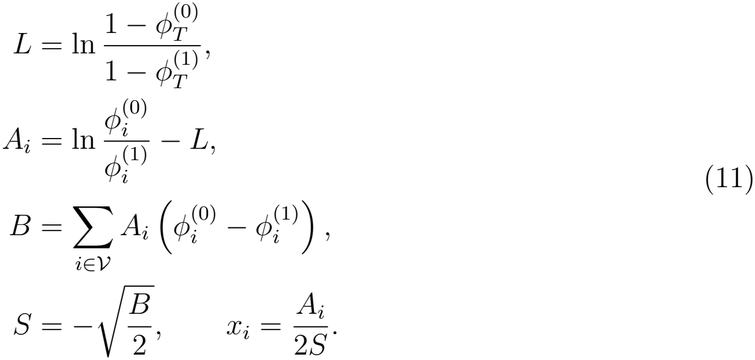

The real solution requires *B >* 0; we used the negative square-root branch for *S*. With coordination number *z* = 6, genomic analyses used the self-contact energies

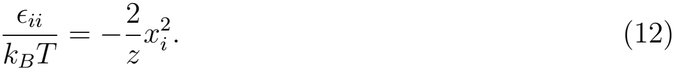

### Histone-mark correlations and genomic tracks

ChIP-seq tracks for matched cell types were obtained from ENCODE and averaged over the same 200 bp genomic bins used for the energy profiles. The analyzed marks were H3K9me3, H3K27me3, H4K20me1, H3K36me3, H3K79me2, H2AFZ, H3K4me1, H3K4me2, H3K4me3, H3K9ac, and H3K27ac. Blacklisted bins were excluded.

Associations between self-contact energies and ChIP-seq signals were quantified using Spearman correlations at 200 bp and 10 kb resolution. For the latter, values were averaged within nonoverlapping 10 kb bins, retaining bins with at least half of the constituent 200 bp values available. At each resolution, correlations used a common set of bins with finite energy and signal across all marks included for that cell type.

## Acknowledgement

This work was supported by the National Institutes of Health (Grant R35GM133580).

## Data and materials availability

All code used for the results in this paper can be accessed at https://github.com/ZhangGroup-MITChemistry/contact-energy-derivation

