## Supporting Information for "Inferring effective interactions from multicomponent phase coexistence"

### Supporting Information: Inferring effective interactions from multicomponent phase coexistence

E-mail: binz@mit.edu


We apply a lattice model to simplify the problem and use the approach originally used by Flory-Huggins solution theory.[S1–S4]

#### System setup

Consider a system composed of $N$ different types of solute particles in a homogeneous solution with a solvent. The homogeneous solution ($\alpha = H$) then undergoes phase separation into two phases, a dilute phase ($\alpha = 0$) and a condensed phase ($\alpha = 1$). Let $\omega_i^{(\alpha)}$ be the total number of particles of type $i$ in phase $\alpha$, where $i = 0$ denotes solvent and $i \in \{1, \ldots, N\}$ denotes solute particles, and $\alpha \in \{0, 1, H\}$. Note the total number of particles of each type is conserved, i.e. $\omega_i^{(H)} = \omega_i^{(0)} + \omega_i^{(1)}, \forall i$. We define $\Omega^{(\alpha)} = \sum_{k=1}^{N} \omega_k^{(\alpha)}$ to be the sum of **all solute particles** in phase $\alpha$.

### Lattice model

Now, consider the case where the solvent particles each occupy one site in a three-dimensional lattice and the solute particles each occupy $v$ lattice sites, where $v$ is a positive integer. Then, we denote the volume occupied by all the particles of type $i$ in phase $\alpha$ as $v_i^{(\alpha)}$, and the volume fraction as $\phi_i^{(\alpha)} = \frac{v_i^{(\alpha)}}{V^{(\alpha)}}$. Per the setup, $v_0^{(\alpha)} = \omega_0^{(\alpha)}$ and $v_i^{(\alpha)} = v\omega_i^{(\alpha)}, \forall i \in \{1, \ldots, N\}$. We define $V^{(\alpha)}$ to be the total volume (i.e. the total number of lattice sites) occupied by all components in phase $\alpha$. Note that $V^{(\alpha)} = \omega_0^{(\alpha)} + v\Omega^{(\alpha)}$. We define $\phi_T^{(\alpha)} = \sum_{k=1}^{N} \phi_k^{(\alpha)}$ to be the total volume fraction occupied by all solute particles in phase $\alpha$. Note that $\phi_T^{(\alpha)} + \phi_0^{(\alpha)} = 1$.

In the lattice model, each lattice site contacts $z$ other sites. For a three-dimensional cubic lattice, for instance, $z = 6$.

### Contact energies and the exchange parameter

We define an exchange parameter $\chi_{ij}$ between particles $i$ and $j$ as follows.

$$\chi_{ij} = \frac{z}{2k_BT} \left( \frac{\epsilon_{ii} + \epsilon_{jj}}{2} - \epsilon_{ij} \right) \tag{S1}$$

Each $\epsilon_{ij}$ is the contact energy between particles $i$ and $j$. $\epsilon_{ij} > 0$ indicates repulsion between particles $i$ and $j$ while $\epsilon_{ij} < 0$ indicates attraction. Note that exchange parameters are by definition always 0, i.e. $\chi_{ii} = 0, \forall i$.

### Free energy of solution

The expression for free energy of solution incorporating both the energetic and entropic terms has been derived elsewhere and we use it here.[S3] To account for the difference in volume between the solute and solvent particles, we use the polymer version of the expression.

$$\frac{F^{(\alpha)}}{V^{(\alpha)} k_B T} = \phi_0^{(\alpha)} \log \phi_0^{(\alpha)} + \frac{1}{v} \sum_{i=1}^{N} \phi_i^{(\alpha)} \log \phi_i^{(\alpha)} - \sum_{j=0}^{N} \sum_{k=0}^{N} \chi_{jk} \phi_j^{(\alpha)} \phi_k^{(\alpha)} \tag{S2}$$

The above expression for the free energy consists of two main parts: the entropy of mixing for the solute particles and the solvent, and an energetic term that accounts for the interactions between them, governed by the exchange parameters $\chi_{jk}$ between particles of type $j$ and type $k$ as defined in Equation S1.

Substituting the solvent specific volume fractions in the above expression and rearranging, we get the following.

$$\begin{aligned} F^{(\alpha)} = V^{(\alpha)} k_B T \Bigg[ & \left(1 - \phi_T^{(\alpha)}\right) \log \left(1 - \phi_T^{(\alpha)}\right) + \frac{1}{v} \sum_{i=1}^{N} \phi_i^{(\alpha)} \log \phi_i^{(\alpha)} \\ & - \sum_{j=1}^{N} \sum_{k=1}^{N} \chi_{jk} \phi_j^{(\alpha)} \phi_k^{(\alpha)} - 2 \left(1 - \phi_T^{(\alpha)}\right) \sum_{j=1}^{N} \chi_{0j} \phi_j^{(\alpha)} \Bigg] \end{aligned} \tag{S3}$$

We note that in the Equation S3 for $F^{(\alpha)}$, both $V^{(\alpha)}$ and all the $\phi_i^{(\alpha)}$ are functions of $\left\{\omega_0^{(\alpha)}, \ldots, \omega_N^{(\alpha)}\right\}$. For ease of notation, we temporarily drop the phase indices $\alpha$ from the superscripts.

$$\begin{aligned} F = V k_B T \Bigg[ & \left(1 - \sum_{k=1}^{N} \phi_k\right) \log \left(1 - \sum_{k=1}^{N} \phi_k\right) + \frac{1}{v} \sum_{i=1}^{N} \phi_i \log \phi_i \\ & - \sum_{j=1}^{N} \sum_{k=1}^{N} \chi_{jk} \phi_j \phi_k - 2 \left(1 - \sum_{k=1}^{N} \phi_k\right) \sum_{j=1}^{N} \chi_{0j} \phi_j \Bigg] \end{aligned} \tag{S4}$$

$$V = \omega_0 + v \sum_{k=1}^{N} \omega_k \tag{S5}$$

$$\phi_i = \frac{v \omega_i}{\omega_0 + v \sum_{k=1}^{N} \omega_k} \tag{S6}$$

### Chemical potential

To determine the conditions for phase separation equilibrium, we must first calculate the chemical potential, $\mu_i^{(\alpha)}$, which represents the change in free energy when a particle of type $i$ is added to phase $\alpha$. By definition of chemical potential, we have the following expression.

$$\mu_i^{(\alpha)} = \frac{\partial F^{(\alpha)}}{\partial \omega_i^{(\alpha)}} \tag{S7}$$

We once again drop the phase indices $\alpha$ from the superscripts for ease of notation. Using the chain rule, we get the following.

$$\mu_i = \frac{\partial F}{\partial V} \cdot \frac{\partial V}{\partial \omega_i} + \sum_{j=1}^{N} \frac{\partial F}{\partial \phi_j} \cdot \frac{\partial \phi_j}{\partial \omega_i} \tag{S8}$$

We solve each of the differentials separately below. Note $\delta_{ij}$ is the Kronecker delta.

$$\frac{\partial F}{\partial V} = \frac{F}{V} \tag{S9}$$

$$\frac{\partial V}{\partial \omega_i} = \left\{ \begin{array}{ll} 1, & \text{for } i = 0 \\ v, & \text{for } i > 0 \end{array} \right\} = v + \delta_{0i}(1 - v) \tag{S10}$$

$$\begin{aligned} \frac{\partial F}{\partial \phi_j} &= V k_B T \left[ -1 - \log \left( 1 - \sum_{k=1}^{N} \phi_k \right) + \frac{\log \phi_j + 1}{v} - 2 \sum_{k=1}^{N} \chi_{jk} \phi_k - 2 \left( 1 - \sum_{k=1}^{N} \phi_k \right) \chi_{0j} + 2 \sum_{k=1}^{N} \chi_{0k} \phi_k \right] \\ &= V k_B T \left[ \frac{1}{v} \log \phi_j + \frac{1 - v}{v} - \log \left( 1 - \sum_{k=1}^{N} \phi_k \right) - 2 \chi_{0j} - 2 \sum_{k=1}^{N} \phi_k \left( \chi_{jk} - \chi_{0j} - \chi_{0k} \right) \right] \end{aligned} \tag{S11}$$

$$\frac{\partial \phi_j}{\partial \omega_i} = \frac{v \left( \delta_{ij} - \phi_j \right) - \delta_{0i} \left( 1 - v \right) \phi_j}{V} = \frac{v}{V} \left( \delta_{ij} - \phi_j - \delta_{0i} \phi_j \left( \frac{1 - v}{v} \right) \right) \tag{S12}$$

Putting all of these together and simplifying, we have the following result.

$$
\begin{aligned}
\mu_i =& \frac{F\left(v + \delta_{0i}(1 - v)\right)}{V} + \\
& v k_B T \sum_{j=1}^{N} \left[ \left( \frac{1}{v} \log \phi_j + \frac{1 - v}{v} - \log \left( 1 - \sum_{k=1}^{N} \phi_k \right) - 2\chi_{0j} - 2 \sum_{k=1}^{N} \phi_k \left( \chi_{jk} - \chi_{0j} - \chi_{0k} \right) \right) \cdot \right. \\
& \left. \left( \delta_{ij} - \phi_j - \delta_{0i} \phi_j \left( \frac{1 - v}{v} \right) \right) \right]
\end{aligned}
\tag{S13}
$$

We substitute for $F$ using Equation S4.

$$
\begin{aligned}
\frac{\mu_i}{v k_B T} =& \frac{v + \delta_{0i}(1 - v)}{v} \left[ (1 - \phi_T) \log (1 - \phi_T) + \frac{1}{v} \sum_{j=1}^{N} \phi_j \log \phi_j - \sum_{j=1}^{N} \sum_{k=1}^{N} \chi_{jk} \phi_j \phi_k - 2 (1 - \phi_T) \sum_{j=1}^{N} \chi_{0j} \phi_j \right] \\
& + \sum_{j=1}^{N} \left[ \left( \frac{1}{v} \log \phi_j + \frac{1 - v}{v} - \log (1 - \phi_T) - 2\chi_{0j} - 2 \sum_{k=1}^{N} \phi_k \left( \chi_{jk} - \chi_{0j} - \chi_{0k} \right) \right) \cdot \right. \\
& \left. \left( \delta_{ij} - \phi_j - \delta_{0i} \phi_j \left( \frac{1 - v}{v} \right) \right) \right]
\end{aligned}
\tag{S14}
$$

For all solute components, i.e. $i \neq 0$, we simplify as follows, canceling terms where possible.

$$
\begin{aligned}
\frac{\mu_i}{v k_B T} =& 2 \sum_{j=1}^{N} \sum_{k=1}^{N} \phi_j \phi_k \left( \chi_{jk} - \chi_{0j} - \chi_{0k} \right) - \sum_{j=1}^{N} \sum_{k=1}^{N} \chi_{jk} \phi_j \phi_k + 2 \phi_T \sum_{j=1}^{N} \chi_{0j} \phi_j \\
& + \left( \frac{1 - v}{v} \right) (1 - \phi_T) + \frac{1}{v} \log \phi_i - 2\chi_{0i} - 2 \sum_{k=1}^{N} \phi_k \left( \chi_{ik} - \chi_{0i} - \chi_{0k} \right)
\end{aligned}
\tag{S15}
$$

We rewrite $2\phi_T \sum_{j=1}^{N} \chi_{0j}\phi_j$ as follows. Note that the indices $j$ and $k$ are interchangeable.

$$
\begin{aligned}
2\phi_T \sum_{j=1}^{N} \chi_{0j}\phi_j &= \sum_{k=1}^{N} \phi_k \sum_{j=1}^{N} \chi_{0j}\phi_j + \sum_{k=1}^{N} \phi_k \sum_{j=1}^{N} \chi_{0j}\phi_j \\
&= \sum_{k=1}^{N} \phi_k \sum_{j=1}^{N} \chi_{0j}\phi_j + \sum_{j=1}^{N} \phi_j \sum_{k=1}^{N} \chi_{0k}\phi_k \\
&= \sum_{k=1}^{N} \sum_{j=1}^{N} \chi_{0j}\phi_j\phi_k + \sum_{j=1}^{N} \sum_{k=1}^{N} \chi_{0k}\phi_j\phi_k \\
&= \sum_{j=1}^{N} \sum_{k=1}^{N} \phi_j\phi_k \left(\chi_{0j} + \chi_{0k}\right)
\end{aligned}
\tag{S16}
$$

Substituting the above back in Equation S15, and simplifying we get the following final result for chemical potential for all solute components ($i \neq 0$). We also return the phase indices $\alpha$ to the superscripts.

$$
\begin{aligned}
\mu_i^{(\alpha)} = v k_B T &\left( \frac{\log \phi_i^{(\alpha)} + (1 - v)\left(1 - \phi_T^{(\alpha)}\right)}{v} - 2\chi_{0i} - 2 \sum_{j=1}^{N} \left(\chi_{ij} - \chi_{0i} - \chi_{0j}\right) \phi_j^{(\alpha)} \right. \\
&\left. + \sum_{j=1}^{N} \sum_{k=1}^{N} \left(\chi_{jk} - \chi_{0j} - \chi_{0k}\right) \phi_j^{(\alpha)} \phi_k^{(\alpha)} \right)
\end{aligned}
\tag{S17}
$$

Applying a similar procedure for the solvent case ($i = 0$) we get the below expression for chemical potential.

$$
\mu_0^{(\alpha)} = k_B T \left( \log\left(1 - \phi_T^{(\alpha)}\right) + \left(\frac{v - 1}{v}\right) \phi_T^{(\alpha)} + \sum_{j=1}^{N} \sum_{k=1}^{N} \left(\chi_{jk} - \chi_{0j} - \chi_{0k}\right) \phi_j^{(\alpha)} \phi_k^{(\alpha)} \right) \tag{S18}
$$

Note that if $v = 1$ (i.e. solvent and solute particles have the same volume), then Equation S17 and Equation S18 simplify to the following.

$$
\mu_i^{(\alpha)} = k_B T \left( \log \phi_i^{(\alpha)} - 2\chi_{0i} - 2 \sum_{j=1}^{N} \left(\chi_{ij} - \chi_{0i} - \chi_{0j}\right) \phi_j^{(\alpha)} + \sum_{j=1}^{N} \sum_{k=1}^{N} \left(\chi_{jk} - \chi_{0j} - \chi_{0k}\right) \phi_j^{(\alpha)} \phi_k^{(\alpha)} \right) \tag{S19}
$$

$$\mu_0^{(\alpha)} = k_B T \left( \log \left( 1 - \phi_T^{(\alpha)} \right) + \sum_{j=1}^{N} \sum_{k=1}^{N} \left( \chi_{jk} - \chi_{0j} - \chi_{0k} \right) \phi_j^{(\alpha)} \phi_k^{(\alpha)} \right) \tag{S20}$$

### Equilibrium phase separation

At equilibrium, the chemical potential of each component in the two phases must be equal, i.e. $\mu_i^{(0)} = \mu_i^{(1)} \forall i$. We can use Equation S17 to solve for contact energies under this constraint.

$$\begin{aligned}
&\frac{\log \phi_i^{(0)} + (1 - v) \left( 1 - \phi_T^{(0)} \right)}{v} - 2 \sum_{j=1}^{N} \left( \chi_{ij} - \chi_{0i} - \chi_{0j} \right) \phi_j^{(0)} + \sum_{j=1}^{N} \sum_{k=1}^{N} \left( \chi_{jk} - \chi_{0j} - \chi_{0k} \right) \phi_j^{(0)} \phi_k^{(0)} \\
= &\frac{\log \phi_i^{(1)} + (1 - v) \left( 1 - \phi_T^{(1)} \right)}{v} - 2 \sum_{j=1}^{N} \left( \chi_{ij} - \chi_{0i} - \chi_{0j} \right) \phi_j^{(1)} + \sum_{j=1}^{N} \sum_{k=1}^{N} \left( \chi_{jk} - \chi_{0j} - \chi_{0k} \right) \phi_j^{(1)} \phi_k^{(1)}
\end{aligned} \tag{S21}$$

This equation establishes the equilibrium condition. Our goal now is to rearrange it to solve for the unknown interaction energies $\epsilon_{ij}$.

$$\begin{aligned}
\sum_{j=1}^{N} \sum_{k=1}^{N} \left( \chi_{jk} - \chi_{0j} - \chi_{0k} \right) \left( \phi_j^{(0)} \phi_k^{(0)} - \phi_j^{(1)} \phi_k^{(1)} \right) - 2 \sum_{j=1}^{N} \left( \chi_{ij} - \chi_{0i} - \chi_{0j} \right) \left( \phi_j^{(0)} - \phi_j^{(1)} \right) \\
= -\frac{1}{v} \log \frac{\phi_i^{(0)}}{\phi_i^{(1)}} + \left( \frac{1 - v}{v} \right) \left( \phi_T^{(0)} - \phi_T^{(1)} \right)
\end{aligned} \tag{S22}$$

To make this system of equations solvable, we introduce a key assumption that the pairwise interaction energies can be factored into the individual contributions from each partner. This is analogous to a geometric mixing rule for the energies and allows us to solve for the $N^2$ interaction energies by obtaining solutions for the $N$ parameters $\xi_i$ for each particle. We note the following from Equation S1.

$$\chi_{jk} - \chi_{0j} - \chi_{0k} = \frac{-z}{2 k_B T} \left( \epsilon_{jk} - \epsilon_{0j} - \epsilon_{0k} + \epsilon_{00} \right) \tag{S23}$$

Define $\vec{\xi}$ such that the following holds.

$$\epsilon_{jk} = \frac{-2k_BT}{z}\xi_j\xi_k \tag{S24}$$

Additionally, define $\vec{x}$ such that $x_i = \xi_i - \xi_0$. Then, Equation S23 simplifies to the following.

$$\chi_{jk} - \chi_{0j} - \chi_{0k} = \left(\xi_j - \xi_0\right)\left(\xi_k - \xi_0\right) = x_j x_k \tag{S25}$$

Note that the following expression relates $\vec{x}$ with the contact energies $\epsilon$.

$$\epsilon_{jk} = \frac{-2k_BT}{z}\left(x_j + \xi_0\right)\left(x_k + \xi_0\right) \tag{S26}$$

Substituting Equation S25 back into Equation S22 and simplifying, we get the following.

$$\frac{1}{v}\log\frac{\phi_i^{(0)}}{\phi_i^{(1)}} - 2x_i\sum_{j=1}^{N}x_j\left(\phi_j^{(0)} - \phi_j^{(1)}\right) - \left(\frac{1-v}{v}\right)\left(\phi_T^{(0)} - \phi_T^{(1)}\right) + \sum_{j=1}^{N}\sum_{k=1}^{N}\left(x_jx_k\right)\left(\phi_j^{(0)}\phi_k^{(0)} - \phi_j^{(1)}\phi_k^{(1)}\right) = 0 \tag{S27}$$

In addition to Equation S27 derived from the equilibrium constraint on the solute chemical potentials, we also have that $\mu_0^{(0)} = \mu_0^{(1)}$, and we use Equation S18 to derive an additional constraint. Note that $2\chi_{0j} = -\left(\xi_0 - \xi_j\right)^2 = -x_j^2$ per Equation S1 and Equation S24.

$$\sum_{j=1}^{N}\sum_{k=1}^{N}\left(x_jx_k\right)\left(\phi_j^{(0)}\phi_k^{(0)} - \phi_j^{(1)}\phi_k^{(1)}\right) = -\log\frac{1-\phi_T^{(0)}}{1-\phi_T^{(1)}} + \left(\frac{1-v}{v}\right)\left(\phi_T^{(0)} - \phi_T^{(1)}\right) \tag{S28}$$

Substituting Equation S28 in Equation S27, we get the following expression.

$$\frac{1}{v}\log\frac{\phi_i^{(0)}}{\phi_i^{(1)}} - 2x_i\sum_{j=1}^{N}x_j\left(\phi_j^{(0)} - \phi_j^{(1)}\right) - \log\frac{1-\phi_T^{(0)}}{1-\phi_T^{(1)}} = 0 \tag{S29}$$

### Solving the reduced exchange equations

Rearranging Equation S29 gives us the following solution for each $x_i$.

$$x_i = \frac{\frac{1}{v} \log \frac{\phi_i^{(0)}}{\phi_i^{(1)}} - \log \frac{1-\phi_T^{(0)}}{1-\phi_T^{(1)}}}{2 \sum_{j=1}^{N} x_j \left( \phi_j^{(0)} - \phi_j^{(1)} \right)} \tag{S30}$$

Multiplying both sides by $\phi_i^{(0)} - \phi_i^{(1)}$ and summing over $i$ gives

$$2S^2 = \sum_{j=1}^{N} \left( \frac{1}{v} \log \frac{\phi_j^{(0)}}{\phi_j^{(1)}} - \log \frac{1-\phi_T^{(0)}}{1-\phi_T^{(1)}} \right) \left( \phi_j^{(0)} - \phi_j^{(1)} \right), \tag{S31}$$

where $S \equiv \sum_{j=1}^{N} x_j (\phi_j^{(0)} - \phi_j^{(1)})$ is the shared scalar, so the denominator in Equation S30 is $2S$. This closes the reduced exchange equations:

$$x_i = \alpha \log \frac{\phi_i^{(0)}}{\phi_i^{(1)}} + \beta, \qquad \alpha = \frac{1}{2vS}, \qquad \beta = -\frac{1}{2S} \log \frac{1-\phi_T^{(0)}}{1-\phi_T^{(1)}}, \tag{S32}$$

with $S$ chosen as the negative square root. This is an overall sign convention: the other branch reverses all propensities and leaves the inferred contact energies unchanged. It does not impose positivity on every $x_i$. No numerical root-finding is required for the reduced equations, whose solution is affine in the logarithmic partition ratio. A nondegenerate real solution requires the right-hand side of the expression for $2S^2$ to be positive; the case $S = 0$ is not covered by this expression. Full chemical-potential matching additionally requires the solvent condition, as examined below.

We can plug this solution for $\vec{x}$ back into Equation S26 to get the pairwise interaction energies between any two interacting solute particles.

The coexistence equations determine the latent interaction parameters only relative to the solvent reference through the quantity $x_i = \xi_i - \xi_0$. Consequently, the absolute interaction energies require an independent estimate of the solvent parameter $\xi_0$. In the absence of such information, we choose the solvent as the reference state by setting

$$\xi_0 = 0, \tag{S33}$$

which corresponds to treating the solvent as an inert reference. This choice fixes the gauge of the interaction matrix without affecting the inferred relative interaction strengths among the solute components.

### A compatibility condition beyond the exchange equations

Equation S29 is obtained by combining the solute and solvent chemical-potential conditions. It therefore expresses equality of the exchange chemical potentials $\mu_i/v - \mu_0$. Solving this reduced equation does not independently ensure that the solvent condition in Equation S28 is satisfied; that condition must also be retained.

To make this distinction explicit, define

$$\begin{aligned}
\Delta\phi_i &= \phi_i^{(0)} - \phi_i^{(1)}, \qquad \Delta\phi_T = \phi_T^{(0)} - \phi_T^{(1)}, \\
q_\alpha &= \sum_i x_i \phi_i^{(\alpha)}, \qquad S = q_0 - q_1, \\
L &= \log \frac{1 - \phi_T^{(0)}}{1 - \phi_T^{(1)}}, \qquad A_i = \frac{1}{v} \log \frac{\phi_i^{(0)}}{\phi_i^{(1)}} - L.
\end{aligned} \tag{S34}$$

From Equation S18, the dimensionless solvent chemical-potential residual is

$$R \equiv \frac{\mu_0^{(0)} - \mu_0^{(1)}}{k_B T} = L + \frac{v - 1}{v} \Delta\phi_T + q_0^2 - q_1^2. \tag{S35}$$

The normalized solute residuals satisfy

$$\frac{\mu_i^{(0)} - \mu_i^{(1)}}{v k_B T} - R = A_i - 2x_i S. \tag{S36}$$

The analytical inverse solution sets $A_i - 2x_i S = 0$ for every solute. Consequently, all normalized chemical-potential residuals equal $R$, but they need not vanish.

Using $x_i = A_i/(2S)$, we obtain

$$\begin{aligned} q_0^2 - q_1^2 &= (q_0 - q_1)(q_0 + q_1) \\ &= S \sum_i x_i \left( \phi_i^{(0)} + \phi_i^{(1)} \right) \\ &= \frac{1}{2} \sum_i A_i \left( \phi_i^{(0)} + \phi_i^{(1)} \right). \end{aligned} \tag{S37}$$

Thus the prescribed compositions must satisfy

$$\begin{aligned} R = L &+ \frac{v-1}{v} \Delta\phi_T \\ &+ \frac{1}{2} \sum_i A_i \left( \phi_i^{(0)} + \phi_i^{(1)} \right) = 0 \end{aligned} \tag{S38}$$

for full chemical-potential matching.

In this incompressible model, solvent equilibrium is equivalent to osmotic-pressure balance. With a common pure-solvent reference and solvent molecular volume $\nu_0$,

$$\frac{\nu_0 \left( \Pi^{(0)} - \Pi^{(1)} \right)}{k_B T} = -R. \tag{S39}$$

### Figures

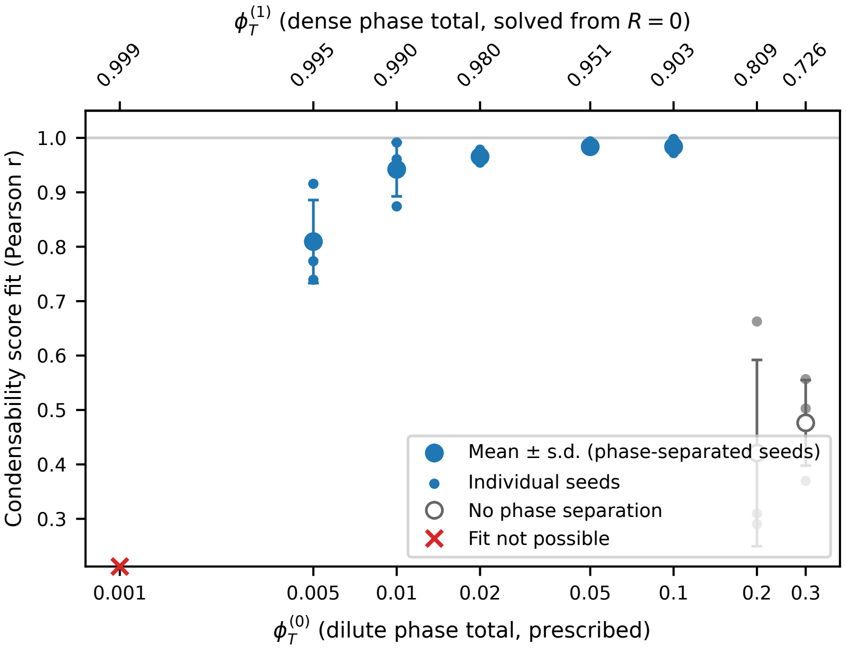


Figure S1: **Agreement between prescribed and simulated condensability across dilute-phase volume fractions.** Systems contained 10,000 particles of $N = 10$ types and followed the slab simulation and analysis protocol described in the main text. The horizontal axis shows the prescribed dilute-phase total solute volume fraction, $\phi_T^{(0)}$; the upper axis shows the corresponding mean dense-phase total, $\phi_T^{(1)}$, solved from $R = 0$. The values are listed in the Supplementary Table. Three synthetic mixtures were generated for each $\phi_T^{(0)}$, and each was simulated using the slab protocol. For each run, the Pearson correlation coefficient $r$ compares the prescribed and simulated condensability scores, $c_i = \log_{10}[\phi_i^{(1)}/\phi_i^{(0)}]$. Small dots show individual runs, with blue indicating runs that met the phase-separation criterion and gray indicating runs that did not. Large filled circles and error bars show the mean ± s.d. across phase-separated runs; when none of the runs phase-separated, an open circle and error bar show the mean ± s.d. across the non-phase-separated runs. A run was classified as phase-separated when the ratio of its simulated condensed- to dilute-phase total solute volume fractions was at least three. Red crosses mark conditions for which no valid correlation could be calculated.

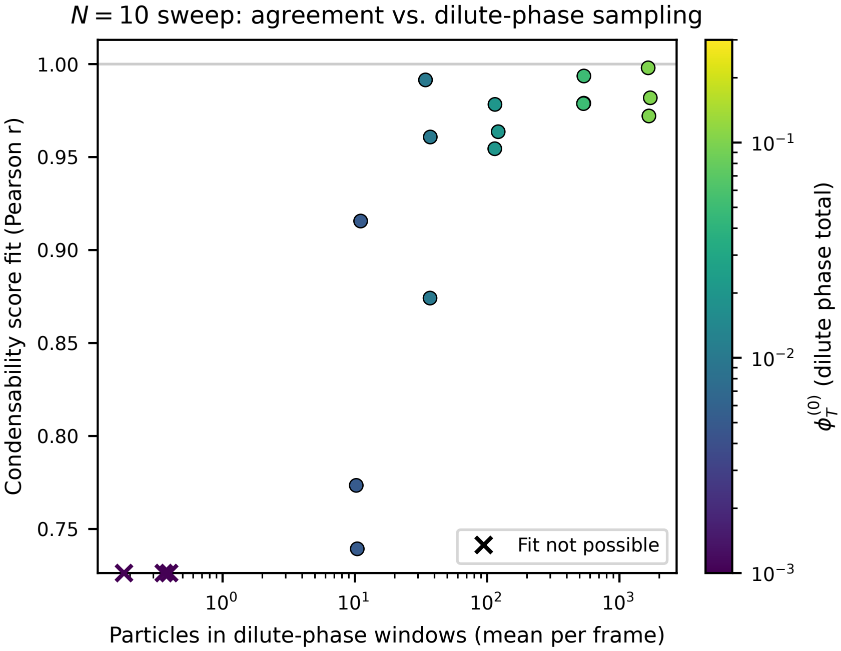


Figure S2: **Relationship between condensability agreement and dilute-phase sampling.** Each point represents one simulation from Figure S1. Pearson $r$ between prescribed and simulated condensability scores is plotted against the total number of particles in the two dilute-phase sampling windows, averaged over the analyzed trajectory. The horizontal axis is logarithmic. Crosses along the lower axis mark runs for which no valid correlation could be calculated; their vertical positions do not represent correlation values. Runs with a simulated condensed-to-dilute total volume-fraction ratio below three were excluded.

(S3) Dill, K. A.; Bromberg, S. *Molecular driving forces: statistical thermodynamics in biology, chemistry, physics, and nanoscience*, 2nd ed.; Garland Science: London ; New York, 2011.

(S4) Jacobs, W. M. Self-Assembly of Biomolecular Condensates with Shared Components. *Physical Review Letters* **2021**, *126*, 258101.
